# Developmental Trajectory of Mouse Ultrasonic Vocalizations with and without Sensory Experience

**DOI:** 10.64898/2026.12.22.776173

**Authors:** Chih-Ting Chen, Didhiti Mukherjee, Patrick O. Kanold

## Abstract

Ultrasonic vocalizations (USVs) are a prominent mode of intra-species communication in mammals across diverse social contexts beginning early in development. Altered USVs in mouse pups are implicated in neurodevelopmental disorders associated with impaired social behaviors. However, the developmental trajectory of neonatal mouse USVs remains incompletely characterized. We recorded USVs from C57BL/6J mouse pups in the first and second postnatal weeks under isolated conditions. USVs were classified using an automated tool (VocalMat) to extract spectro-temporal features, such as frequency, intensity, and duration of vocalization types. To determine whether peripheral auditory experience is required for normal USV development, we also recorded USVs in pups lacking otoferlin (*Otof*^*-/-*^) with progressive sensorineural hearing impairment. Our analysis revealed that all classified vocalization subtypes in adults are produced by wild type as well as *Otof*^*-/-*^ pups during early development. Certain spectro-temporal properties showed similar age-related changes in both genotypes. Together, these results provide a detailed developmental map of pup call repertoire in isolated conditions and suggest that early peripheral experience is not required for the developmental maturation of call-type dynamics during the early postnatal weeks.

## Introduction

Acoustic or vocal communication is critical and arguably the most important component for establishing and maintaining complex social structures throughout the animal kingdom. Vocalizations are predominant in vertebrates, including rodents, and range from simple tonal signals to complex intricate songs comprising multiple frequency-modulated components [1]. Small rodents, such as mice typically communicate using ultrasonic vocalizations (USVs, >20 kHz), with most calls ranging from 30-120 kHz [2-7]. Mouse USVs could serve as a proxy for social interactions, health and well-being as well as motor performances [5, 8-11] and the spectro-temporal features of USVs could be influenced or altered by age, sex, genetic makeup, social behavior and reproductive states [12]. Therefore, the acoustic features, repertoire and dynamicity of USVs could serve as a robust outcome of neurological functions and socio-communicative behaviors.

The dynamic shift in USVs has been widely studied in social contexts, dominance interactions and stress responses in adult rodents [13-15]. A thorough and detailed spectro-temporal characterization of mouse pup USVs, however, remain understudied. Isolation-induced USVs are predominant during early infancy and reach their peak at the end of the first postnatal week [16, 17]. Pup USVs and have been shown to elicit neural and behavioral responses required for maternal care [18-21]. Self-generated vocalizations have also been recently shown to be associated with auditory cortical activation in neonatal mice [22], suggesting its prominent role in early cortical plasticity. In fact, altered USV counts are often implicated in neurodevelopmental disorders, including genetic and epigenetic models of autism spectrum disorders [23-25], Rett syndrome [26] and schizophrenia [27]. Therefore, a comprehensive analysis of the acoustic features of pup USV profile could serve as a framework for understanding the developmental trajectory of a ubiquitous behavior as well as a phenotypic metric for neurodevelopmental dysfunction.

In the present study, we longitudinally recorded isolation-induced USVs in wild type (WT) C57Bl/6J mouse pups at postnatal day (P) 7/8/9, P10/11 and P12/13/14. To evaluate the role of peripheral sensory input and/or feedback in the development of pup vocal behavior, we also recorded USVs in mouse pups lacking otoferlin at the cochlear ribbon synapses (*Otof*^*-/-*^), resulting in impaired cochlear transmission and progressive sensorineural hearing loss [22, 28, 29]. We classified USVs into different subtypes using an automated tool (VocalMat) [30] and extracted spectro-temporal features, such as frequency, intensity, and duration of vocalization subtypes. Our results show age-related changes in certain parameters of the USV repertoire. These changes were mostly comparable between the WT and *Otof*^*-/-*^ pups suggesting early development of pups USVs is independent of sensory experience during the first two postnatal weeks. Together, these results provide a descriptive and comprehensive template of an early innate vocal behavior in newborn mice that could shed light onto the early phenotypical changes in later-emerging neurodevelopmental disorders.

## Materials and methods

### Animals

All procedures described here were approved by the Institutional Animal Care and Use Committee (IACUC) at Johns Hopkins University, Baltimore, Maryland, USA. Experiments were performed longitudinally on C57Bl/6J (n=10 pups; JAX strain no. 000664), and *Otof*^*-/-*^ (n=9 pups; bred in house, founders were gift by Dr. Tobias Moser, Göttingen) mouse pups of both sexes aged between P7-P14. Pups were raised with their parents in standard laboratory cages in a 12-h light/12-h dark condition in the institutional animal colony. Food and water were provided *ad libitum*.

### Recording of vocalizations

Vocalizations were recorded longitudinally in each pup at P7/8/9 (before ear-opening), P10/11 (at ear-opening), and at P12/13/14 (after ear-opening) in isolated conditions. All pups from any litter were recorded on the same day and all recordings were performed between 10:00 am and 1:00 pm. On the day of the recording, the pup was isolated from the home cage and was placed inside a plexiglass beaker inside a sound-attenuated recording rig. An ultrasonic condenser microphone (2-200 kHz, Avisoft Bioacoustics, Nordbahn, Germany) was placed on top of the beaker, ∼10 cm away from the pup. After acclimating for ∼5 minutes, vocalizations were recorded using Avisoft-Recorder system for 10 minutes (**Fig. 1A**). After the recording session, the pup was returned to the home cage. All pups were recorded at all three ages.

**Figure 1.**
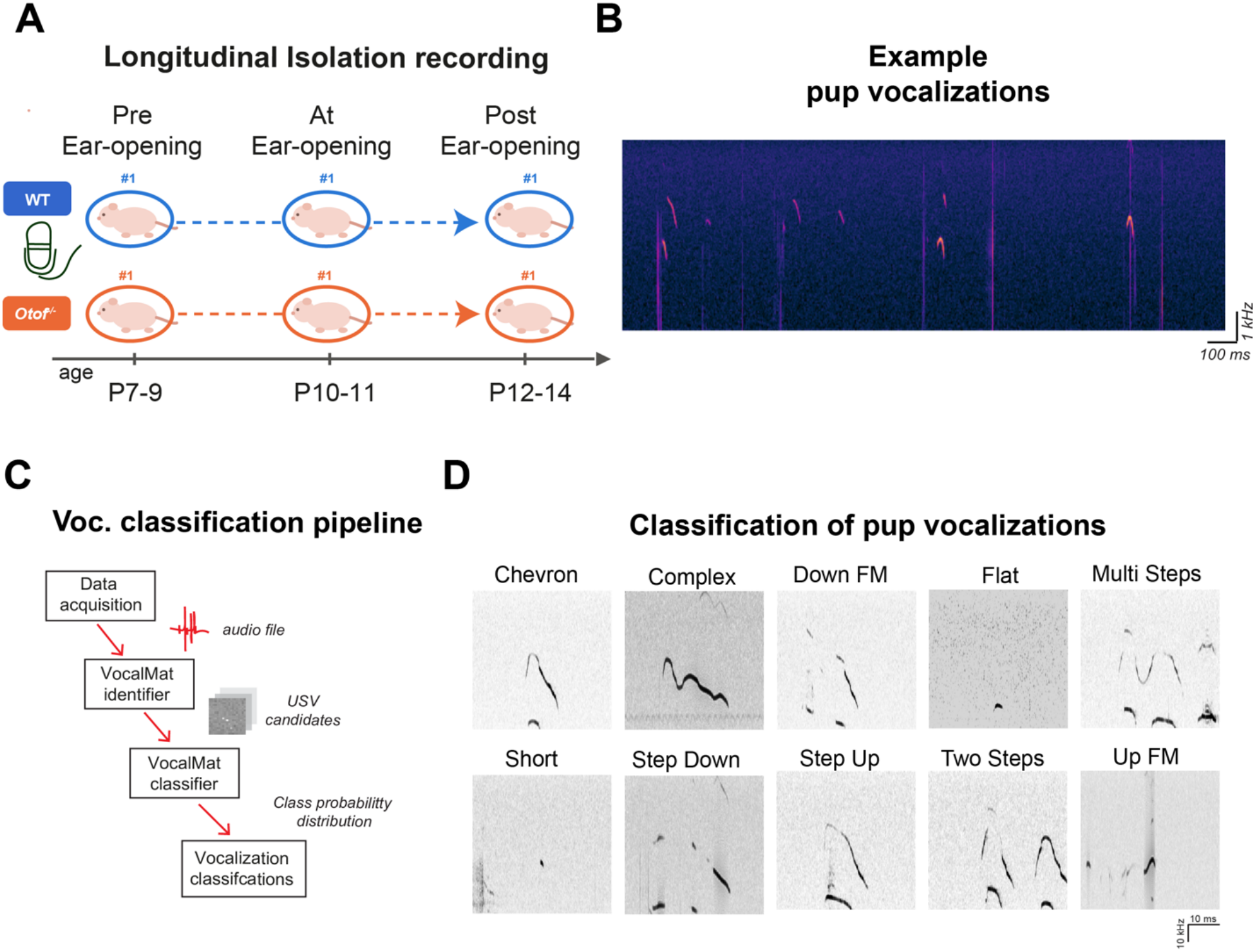
Self-vocalizations in neonatal mice in isolated conditions. **A**. Vocalizations were recorded longitudinally in WT and *Otof*^*-/-*^ mouse pups using an ultrasonic microphone, in isolated conditions at three different ages. Same individuals followed P7-P14. **B**. Raw traces showing recorded vocalizations in an example P9 pup. **C**. Pipeline for analyses of recorded pup vocalizations using an automated tool VocalMat. **D**. Images showing self-vocalizations of newborn pups could be classified into different classes using VocalMat (recreated with permission from *Mukherjee et al*., *2026*)

### Data Analysis

#### Vocalizations

The recorded audio files (.wav) were first processed using VocalMat [30], a software developed to measure various parameters of mouse vocalization, including onset, offset, mean frequency, and intensity, and to classify each vocalization into one of twelve categories based on spectro-temporal patterns. First, we calculated the total vocalization count in each pup and compared it across ages and between genotypes. Next, USVs were classified into one of eleven subtypes. We calculated the proportion, mean duration, inter-event interval, frequency and intensity separately for each subtype and compared each parameter across ages and between genotypes. We also calculated and compared the inter-event interval of any two consecutive calls, irrespective of their types.

#### Statistics

For each measure, we performed three analyses as described below:

I. *Age effect in WT and Otof*^*-/-*^: We performed repeated-measures ANOVA (Greenhouse-Geisser) and Friedman test, and paired sample t-test or Wilcoxon’s signed rank tests between any two ages. We also tested whether the age trend differed by sex.
II. *Genotype x age (if the trajectories differed):* We performed split-plot ANOVA and a permutation test.
III. *WT vs Otof*^*-/-*^ *at each age:* We performed Welch t-test or Mann-Whitney nonparametric test.

For per subtype measures, we applied Benjamini-Hochberg FDR correction across the 11 call classes. All statistical tests were done with a significance threshold of 0.05. Results are shown as mean±SEM unless stated otherwise.

## Results

We recorded isolation induced vocalizations in WT and *Otof*^*-/-*^ pups at P7-9, P10-11 and P12-14 using an ultrasonic condenser microphone inside a sound-attenuated recording rig (**Fig. 1A**). Across ages and genotypes, 21032 vocalizations were identified and analyzed in this study. The recorded audio files (.wav) in Avisoft software (**Fig. 1B**) were analyzed using a multistep pipeline in VocalMat [30] (**Fig. 1C**) and classified into eleven classes (and noise). All classes (i.e.; chevron, complex, down-fm, flat, multi-steps, reverse-chevron, short, step-down, step-up, two-steps and up-fm,) as identified in adults [30], were recorded in both WT and *Otof*^*-/-*^ pups at all three ages (**Fig. 1D**).

### Total vocalization count does not change with age or genotype

To examine whether mouse pups vocalize in their normal rearing conditions, we previously recorded vocalizations in newborn litters inside standard laboratory cages within our animal facility chronically over 3 days (P6-8). We identified different subtypes of USVs in all litters over days (**Fig. S1**) [22], suggesting pups produce vocalizations in their normal housing conditions. We converted the 24-h ‘with dam’ recordings to calls/10-minute and compared the counts with those from 10-min isolation recordings. Total number of vocalizations was, however, significantly lower when compared with isolated conditions (mean count, isolation: 434; with dam: 14.4; P<0.001; **Fig. 2A**). For the isolated recordings, we first compared the total vocalization count in a 10-min recording window (irrespective of classes) across ages and genotypes. The count tended to decrease from P10-11 to P12-14 only in WT (p>0.05). We did not observe any other age difference in either WT or *Otof*^*-/-*^ (mean count; WT-P7-9: 434, P10-11: 428, P12-14: 291; *Otof*^*-/-*^-P7-9: 319, P10-11: 367, P12-14: 370, p>0.05; **Fig. 2B**). The total count in WT and *Otof*^*-/-*^ was comparable at all three ages (p>0.05; **Fig. 2C**). We also did not find a sex difference in total vocalization count at any ages in both WT and *Otof*^*-/-*^ (p>0.05; **Fig. 2D**).

**Figure 2.**
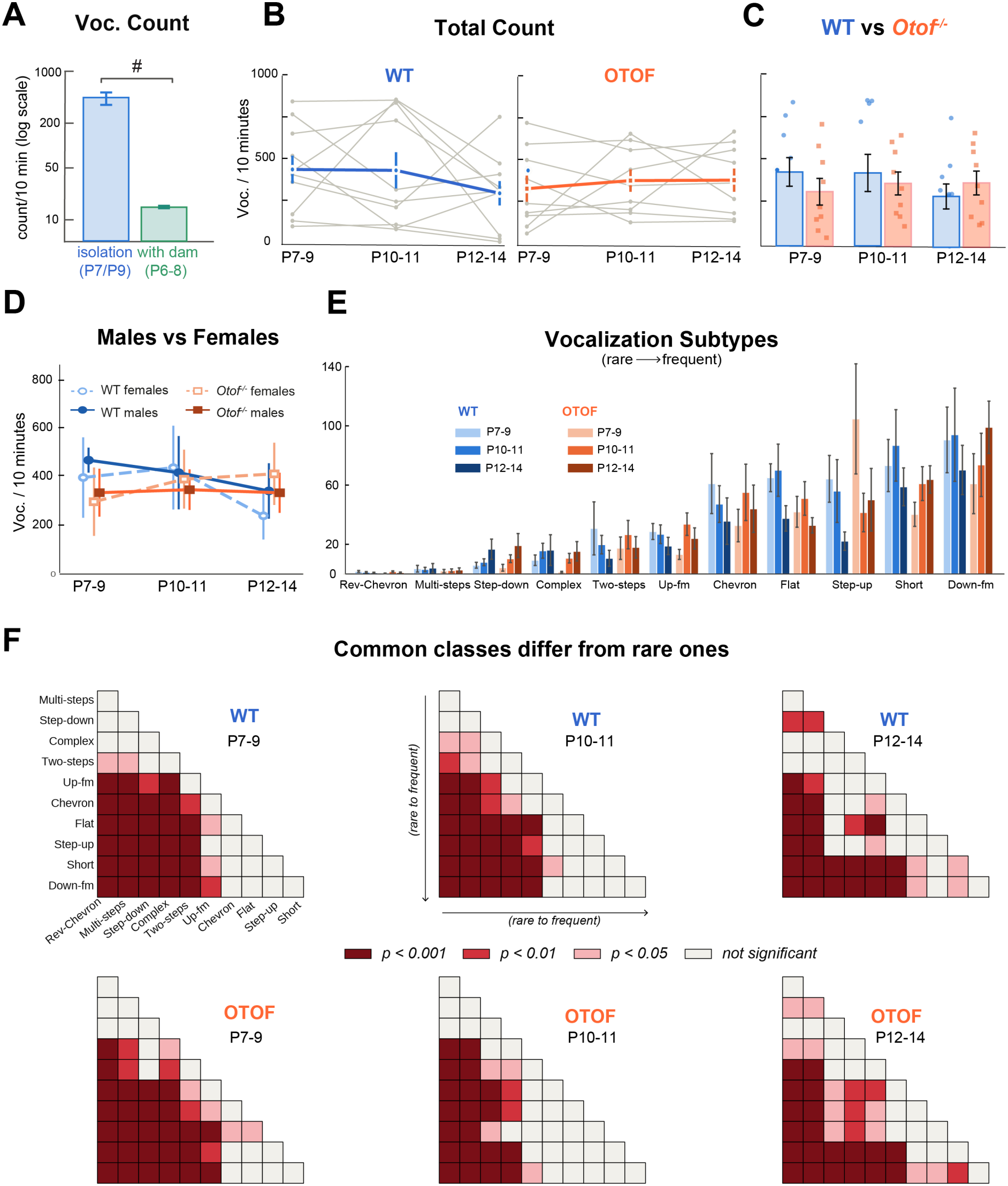
Total vocalization count does not differ with age and genotype. **A**. Bar graphs showing vocalization count in WT pups was higher (p=0.002) in isolated conditions (blue) than that recorded with dam (green) inside home cages. Data shown in log scale. To compare with 10-minute recordings in isolated conditions (n=10 pups), 24-h with dam recordings were converted to calls/10-min (n=24 values, 3 litters). **B**. Total count of vocalizations remains consistent across ages in WT and *Otof*^*-/-*^ pups. **C**. Total vocalization count does not differ between WT and *Otof*^*-/-*^ pups at any developmental age. **D**. Total vocalization count does not differ between males and females at any age across genotypes. **E**. All vocalization subtypes are identified in WT and *Otof*^*-/-*^ pups at all ages. **F**. Common vocalization class counts differ (ps<0.05) from rare ones in WT and *Otof*^*-/-*^ pups at all ages.

Next, we compared the total count of vocalization subtypes in a 10-min recording window. As shown in **Fig. 2E**, reverse chevron and multi-steps were among the rarest in both genotypes, whereas down-fm, short and step-up were among the most frequent. We aligned the class counts form rare to frequent (**Fig. 2E, F**) and then compared the counts between each pair of classes. We found that the common classes (down-fm, short, flat, step-up, chevron) differ significantly (p<0.05) from the rare ones (multi-steps, reverse chevron, complex, step-down) at all ages, whereas the neighboring pairs mostly do not differ (p>0.05, **Fig. 2F**). We did not find any differences in total counts in any subtype between WT and *Otof*^*-/-*^ (**Fig. S2**). Together these results suggest that the trajectory of overall vocalization count does not require peripheral experience during the first two postnatal weeks.

### Proportion of vocalization classes and mean duration of calls differ with age and genotype

We next calculated the proportion of each class (class count/total vocalization count) and compared across ages and genotypes. In WT pups, step-up and flat calls decreased with age (ANOVA ps<0.02), whereas short and step-down calls increased with age (ANOVA ps<0.05; **Fig. 3A**). The age-related changes in directionality of different calls could explain the lack of age-related differences in total call number observed in Fig. 2. In *Otof*^*-/-*^ pups, the only age-related decline was observed in step-up calls (ANOVA p<0.001). Down-fm calls were more frequent at P12-14 than those at P7-9 (Holm’s p<0.02), whereas complex showed an increase at P10-11 from those at P7-9 (Holm’s p<0.04, **Fig. 3B**). The other classes did not show any age-related changes in either genotype (ps>0.05; **Fig S3**). The proportion of step-up calls was significantly higher in *Otof*^*-/-*^ at P7-9 than WT (p<0.04) and became comparable at the older ages (**Fig. 3C**). These observed changes could indicate a temporal shift in vocal maturation in *Otof*^*-/-*^ pups for certain calls.

**Figure 3.**
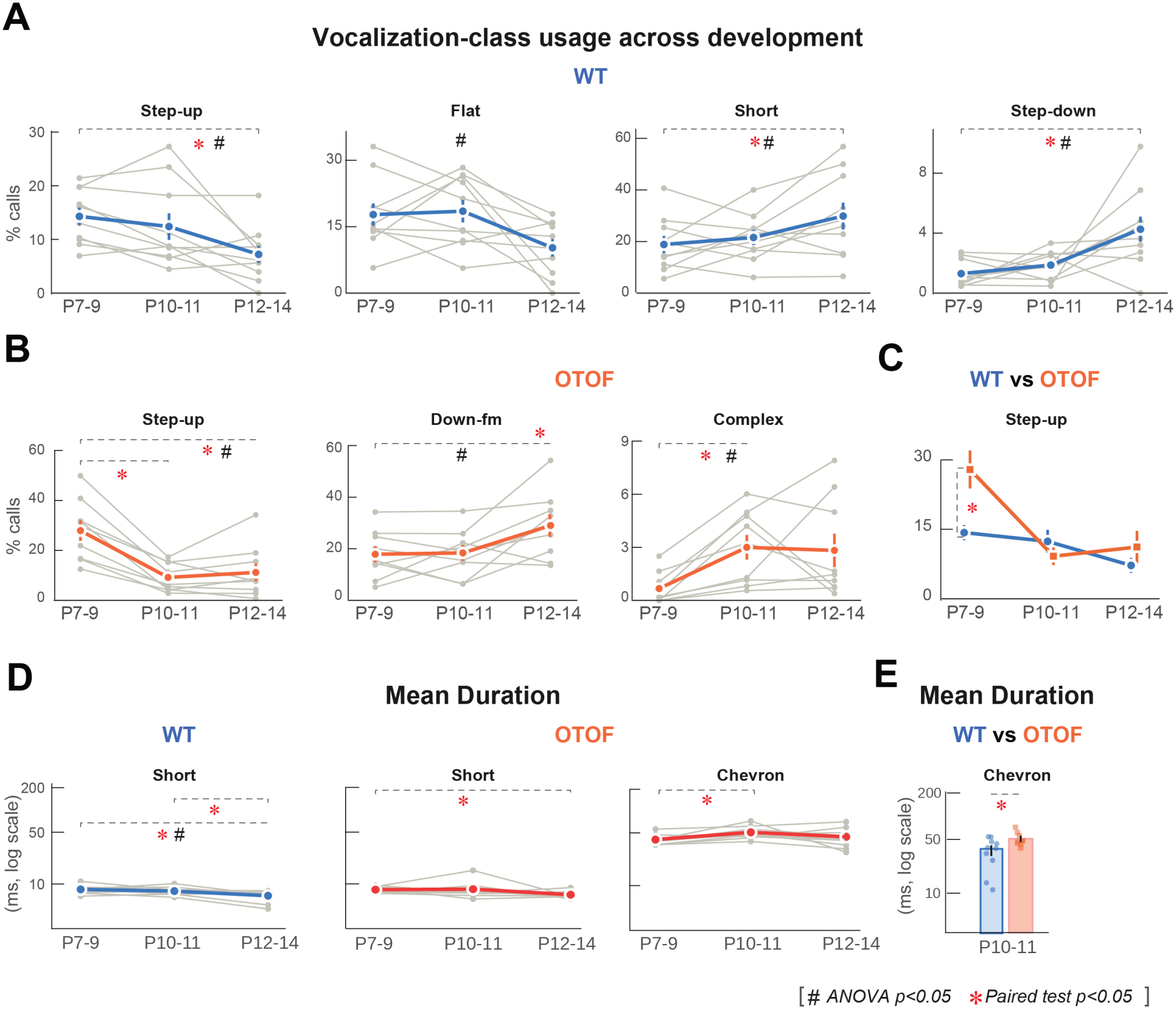
Class proportions and call duration differ with age in WT and *Otof*^*-/-*^ pups. **A**. Percentage of Step-up and flat decreases whereas that of Short and Step-down increases with age in WT pups. **B**. Percentage of Step-up decreases whereas that of Down-FM and Complex increases with age in *Otof*^*-/-*^ pups. **C**. Percentage of Step-up calls is higher in *Otof*^*-/-*^ than WT pups at P7-9 (p=0.033). **D**. Short calls become shorter with age in WT and *Otof*^*-/-*^ pups. Chevron in *Otof*^*-/-*^ pups is longer at P10-11 than P7-9. **E**. Chevron calls are longer in *Otof*^*-/-*^ than WT pups at P10-11 (p=0.023). # indicates ANOVA p<0.05, * indicates Holm P (for paired tests) <0.05. Individual significant p values for age-related changes in each class in WT and *Otof*^*-/-*^ pups are listed in Table 1.

We next calculated the mean duration of calls in each class. We observed that the short calls become shorter with age in WT pups (ANOVA p<0.04). In *Otof*^*-/-*^, the decrease was observed only at P12-14 from P7-9 (Holm p<0.006). In contrast, chevron calls became longer at P10-11 than those at P7-9 (Holm p<0.05) (**Fig. 3D**). When compared between genotypes, only chevron calls were longer in *Otof*^*-/-*^ at P10-11 (p<0.03) (**Fig. 3E, S4**). These changes in duration of calls could serve as an indicator of the maturation of respiratory and laryngeal musculature or altered arousal states [31].

**Table 1.** Table summarizing significant age-related changes in vocalization measures in WT and *Otof*^*-/-*^ pups.

| **Parameter** | **Genotype** | **Voc. Type** | **# ANOVA p** | **\* Holm p (paired test)** |  |  |
|  |  |  |  | **P7-9 v P10-11** | **P10-11 v P12-14** | **P7-9 v P12-14** |
|---|---|---|---|---|---|---|
| **Proportion (%)** | WT | Step-up | 0.010 |  |  | 0.013 |
|  |  | Flat | 0.042 |  |  | 0.016 |
|  |  | Short | 0.013 |  |  | 0.038 |
|  |  | Step-down | 0.018 |  |  |  |
|  | *Otof<sup>-/-</sup>* | Step-up | <0.001 | <0.001 |  | <0.001 |
|  |  | Down-FM | 0.010 |  |  | 0.019 |
|  |  | Complex | 0.039 | 0.008 |  |  |
| **Duration** | WT | Short | 0.003 |  | 0.037 | 0.013 |
|  | *Otof<sup>-/-</sup>* | Short |  |  |  | 0.005 |
|  |  | Chevron |  | 0.047 |  |  |
| **Max. Frequency** | WT | Two-steps | 0.025 |  |  |  |
|  |  | Step-down | 0.035 |  |  |  |
| **Min. Frequency** | WT | Step-down | 0.002 | 0.041 |  | 0.002 |
|  |  | Complex | 0.029 |  |  |  |
|  |  | Step-up | 0.045 |  |  |  |
|  | *Otof<sup>-/-</sup>* | Flat |  |  |  | 0.012 |
| **Mean Intensity** | WT | Flat | <0.001 | 0.049 | <0.001 | <0.001 |
|  |  | Short | <0.001 |  | 0.002 | <0.001 |
|  |  | Down-FM | <0.001 | 0.013 | 0.005 | 0.003 |
|  |  | Step-up | <0.001 | 0.010 | 0.020 | <0.001 |
|  |  | Two-steps | <0.001 |  | 0.006 | 0.010 |
|  |  | Complex | <0.001 |  | 0.014 | 0.014 |
|  |  | Multi-steps | 0.003 |  |  | 0.009 |
|  |  | Chevron | 0.004 |  |  | 0.003 |
|  |  | Up-FM | 0.006 |  |  | 0.035 |
|  |  | Rev. Chevron | 0.011 |  |  |  |
|  | *Otof<sup>-/-</sup>* | Chevron | <0.001 |  | 0.003 | 0.003 |
|  |  | Up-FM | <0.001 |  | 0.008 | 0.008 |
|  |  | Down-FM | <0.001 |  |  | 0.006 |
|  |  | Flat | <0.001 |  | 0.005 | 0.015 |
|  |  | Short | 0.001 |  | 0.012 | 0.030 |
|  |  | Complex | 0.002 |  | 0.038 | 0.026 |
|  |  | Step-up | 0.008 |  |  | 0.041 |
|  |  | Two-steps | 0.008 |  | 0.042 | 0.042 |

### Frequency of calls differs with age and genotype

A change in USV frequency is observed when mice transition from infancy to adulthood. To see if such changes exist in early development, we calculated and compared the lowest (min) and highest (max) frequency of USV classes across ages and genotypes. In WT, two-steps and step-down showed an age-related increase in max frequency (ANOVA p<0.04; **Fig. 4A, S5**). No age-related changes were observed in *Otof*^*-/-*^, however, some classes (reverse chevron, step-down, two-steps) showed an elevated max frequency at P10-11 compared to WT pups (Holm ps<0.05, **Fig. 4B**). Similarly, step-down showed an age-related increase in min frequency in WT pups (ANOVA p<0.003), whereas complex and step up showed a decline (ANOVA ps<0.05, **Fig. 4C, S6**). Although in *Otof*^*-/-*^ pups the only increase in min frequency was observed in flat calls (**Fig. 4D)**, overall, the min frequencies of complex and down-FM were higher at P12-14 than those in WT pups (Holm ps<0.03; **Fig. 4E**). These age-related changes in frequencies could suggest underlying changes in aerodynamic mechanisms within the developing larynx. Furthermore, the lack of auditory input in *Otof*^*-/-*^ pups after ear-opening can alter autonomic arousal, thereby shifting laryngeal airflow and modifying call frequencies.

**Figure 4.**
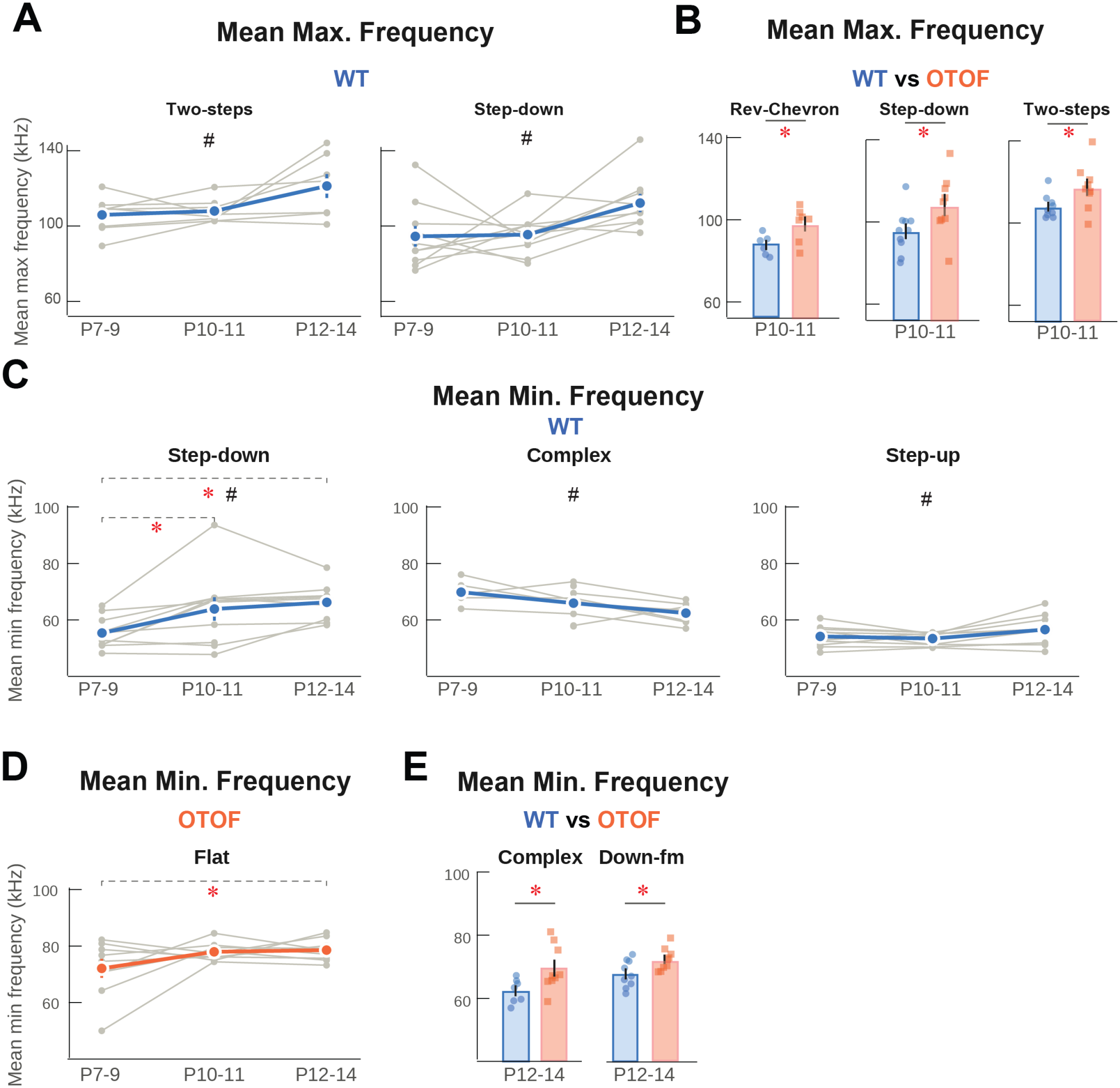
Call frequencies change with age and genotype. **A**. Max. frequency of Two-steps and Step-down shows an age-related increase in WT pups. **B**. Max. frequency is higher in *Otof*^*-/-*^ pups for Reverse-chevron (p=0.022), Step-down (p=0.048) and Two-steps (p=0.043) than WT pups only at P10-11. **C**. Min. frequency of step-down increases and that of Complex and Step-up decreases with age in WT pups. **D**. Mean min. frequency of Flat increase with age in *Otof*^*-/-*^ pups. **E**. Min. frequency is higher in *Otof*^*-/-*^ pups for Complex (p=0.024) and Down-FM (p=0.026) than WT only at P12-14. # indicates ANOVA p<0.05, * indicates Holm P (for paired tests) <0.05. Individual significant p values for age-related changes in each class in WT and *Otof*^*-/-*^ pups are listed in Table 1.

### Calls get quieter with age in both genotypes

To test if call intensities change during postnatal development, we calculated the mean intensity of the calls and compared across ages and genotypes. We observed a consistent age-related decline in mean intensity of call classes in WT and *Otof*^*-/-*^ pups; except for step-down in WT (**Fig. 5A**, ANOVA ps<0.001) and step-down and multi-steps in *Otof*^*-/-*^ pups (**Fig. 5B**, ANOVA ps<0.001). This overall decline in call intensity possibly indicates lower physiological urgency such as lower stress level and enhanced thermogenesis with age resulting in softer, lower-effort vocalizations.

**Figure 5.**
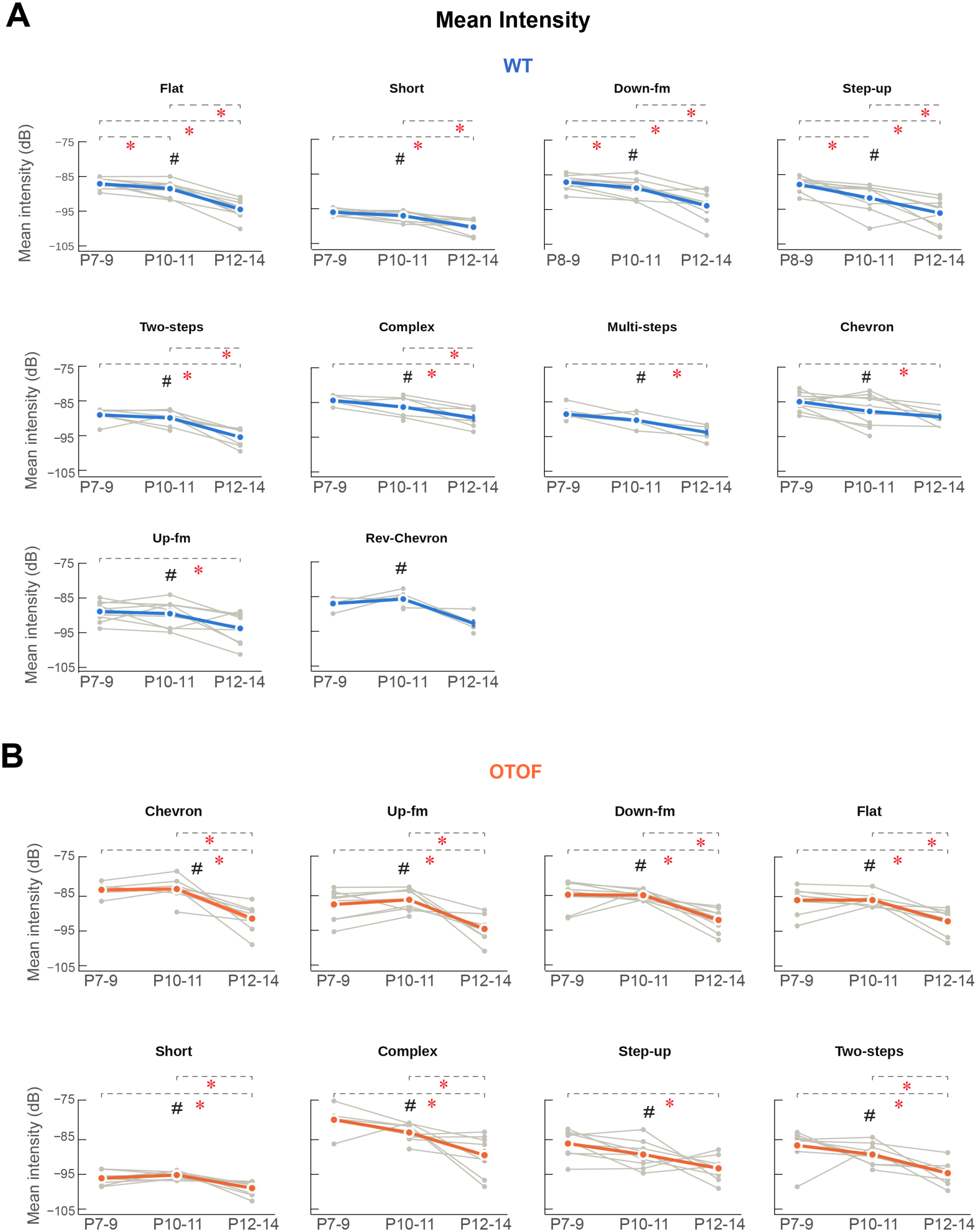
Calls get quieter with age. **A**. The mean intensity of all subtypes shows an age-related decline in WT pups. **B**. The mean intensity of most subtypes shows an age-related decline in *Otof*^*-/-*^ pups. # indicates ANOVA p<0.05, * indicates Holm P (for paired tests) <0.05. Individual significant p values for age-related changes in each class in WT and *Otof*^*-/-*^ pups are listed in Table 1.

## Discussion

In the present study, we longitudinally thoroughly characterized the spectro-temporal properties of isolation-induced USVs in neonatal mouse pups. A recent study characterized pup USVs during the first postnatal week [32]. We performed a comprehensive analysis from P7 through P14 (pre-ear-opening to soon-after hearing onset) and investigated the contribution of peripheral auditory transmission to early vocal development using *Otof*^*-/-*^ mice lacking cochlear transmission [29]. All vocalization classes previously characterized in adult mice were present before ear-opening in both genotypes, consistent with previously published results [30]. Although overall vocalization counts did not differ significantly across ages or genotypes, the relative usage and acoustic properties of individual vocalization classes exhibited age-dependent changes. Several aspects of vocalizations and vocal maturation were comparable between genotypes, with the most consistent developmental change being a reduction in call intensity. Together, these findings suggest that the establishment and early refinement of the mouse vocal repertoire do not critically depend on early peripheral activation, although auditory activity may contribute to the modulation of specific vocal features.

The presence of diverse vocalization patterns, including complex frequency-modulated calls, before hearing onset highlights the predominantly innate nature of mouse vocal behavior. Their emergence in *Otof*^*-/-*^ pups is consistent with previous observations that mice generate species-typical vocalizations without auditory experience [33]. Neural circuits coordinating respiratory and laryngeal motor activity may therefore provide an intrinsic substrate for generating diverse vocal patterns early in development. The preferential representation of certain vocalization classes over others was broadly maintained across ages and genotypes, potentially reflecting differential recruitment of vocal motor programs [34], or the behavioral relevance of specific acoustic patterns. While the exact functional mapping of individual syllables of pup USVs remains an active area of research, different subtypes have been implicated in conveying distinct physiological information and in differentially influencing maternal behavior [35, 36].

The most consistent developmental change was a reduction in recorded vocalization intensity across most call classes in both genotypes. This widespread reduction across acoustically distinct vocalizations suggests a mechanism shared across multiple vocal motor patterns. Increasing thermoregulatory capacity, locomotor competence and physiological independence may reduce the physiological urgency associated with maternal separation, resulting in reduced vocal output [37, 38]. Interestingly, declining call intensity without a statistically detectable reduction in overall call count suggests that vocal initiation and acoustic output may be differentially regulated. Furthermore, the preservation of this developmental change in *Otof*^*-/-*^ pups suggests that auditory feedback of self-generated vocalizations is not essential for this aspect of vocal maturation. Temperature of the pups was not measured in the current study as insertion of the probes is invasive and could potentially act as a stressor and impact vocalization behavior.

Altered neonatal USVs are frequently interpreted as early manifestations of socio-communicative dysfunction in mouse models of neurodevelopmental disorders [10, 39]. However, vocal behavior reflects multiple interacting physiological, sensory, motor and motivational processes. Our findings demonstrate that substantial developmental changes in vocal repertoire composition and acoustic properties may remain undetected when total vocalization count is used as the sole outcome measure. Longitudinal, class-specific characterization may therefore help distinguish transient developmental shifts from persistent vocal abnormalities and provide insights into underlying physiological or motor dysfunction.

In conclusion, a diverse vocal repertoire is established before the onset of low threshold hearing at ear opening and undergoes class-specific refinement during early postnatal development. The preservation of several aspects of vocal maturation in *Otof*^-/-^ pups suggests that intrinsic developmental mechanisms play a predominant role in early vocal behavior. Together, these findings provide a developmental framework for understanding sensory–motor interactions underlying vocal maturation and identifying early vocal phenotypes associated with neurodevelopmental dysfunction.

## Acknowledgements

The study was supported by NIH grant RO1DC009607 (POK) and R21DC020560 (DM).

## References

1. Holy, T.E. and Z. Guo, Ultrasonic songs of male mice. PLoS Biol, 2005. 3(12): p. e386.

2. Brudzynski, S.M., Ultrasonic calls of rats as indicator variables of negative or positive states: acetylcholine-dopamine interaction and acoustic coding. Behav Brain Res, 2007. 182(2): p. 261–73.

3. Ehret, G., Infant rodent ultrasounds -- a gate to the understanding of sound communication. Behav Genet, 2005. 35(1): p. 19–29.

4. Gourbal, B.E., et al., Spectrographic analysis of the ultrasonic vocalisations of adult male and female BALB/c mice. Naturwissenschaften, 2004. 91(8): p. 381–5.

5. Hoffmann, F., K. Musolf, and D.J. Penn, Spectrographic analyses reveal signals of individuality and kinship in the ultrasonic courtship vocalizations of wild house mice. Physiol Behav, 2012. 105(3): p. 766–71.

6. Noirot, E., Ultrasounds and maternal behavior in small rodents. Dev Psychobiol, 1972. 5(4): p. 371–87.

7. Vogel, A.P., A. Tsanas, and M.L. Scattoni, Quantifying ultrasonic mouse vocalizations using acoustic analysis in a supervised statistical machine learning framework. Sci Rep, 2019. 9(1): p. 8100.

8. Moles, A., et al., Ultrasonic vocalizations emitted during dyadic interactions in female mice: a possible index of sociability? Behav Brain Res, 2007. 182(2): p. 223–30.

9. Nyby, J., G.A. Dizinno, and G. Whitney, Social status and ultrasonic vocalizations of male mice. Behav Biol, 1976. 18(2): p. 285–9.

10. Scattoni, M.L., J. Crawley, and L. Ricceri, Ultrasonic vocalizations: a tool for behavioural phenotyping of mouse models of neurodevelopmental disorders. Neurosci Biobehav Rev, 2009. 33(4): p. 508–15.

11. Whitham, J.C. and L.J. Miller, Utilizing vocalizations to gain insight into the affective states of non-human mammals. Front Vet Sci, 2024. 11: p. 1366933.

12. Yao, K., et al., A review of ultrasonic vocalizations in mice and how they relate to human speech. J Acoust Soc Am, 2023. 154(2): p. 650–660.

13. Weiner, B., et al., Social Ultrasonic Vocalization in Awake Head-Restrained Mouse. Front Behav Neurosci, 2016. 10: p. 236.

14. Venkatraman, A., et al., Stress-Induced Ultrasonic Vocalization in Laboratory Rats and Mice: A Scoping Review. Brain Sci, 2024. 14(11).

15. Chabout, J., et al., Male mice song syntax depends on social contexts and influences female preferences. Front Behav Neurosci, 2015. 9: p. 76.

16. Elwood, R.W. and F. Keeling, Temporal organization of ultrasonic vocalizations in infant mice. Dev Psychobiol, 1982. 15(3): p. 221–7.

17. Yin, X., et al., Maternal Deprivation Influences Pup Ultrasonic Vocalizations of C57BL/6J Mice. PLoS One, 2016. 11(8): p. e0160409.

18. D’Amato, F.R., et al., Pups call, mothers rush: does maternal responsiveness affect the amount of ultrasonic vocalizations in mouse pups? Behav Genet, 2005. 35(1): p. 103–12.

19. Fish, E.W., et al., Distress vocalizations in maternally separated mouse pups: modulation via 5-HT(1A), 5-HT(1B) and GABA(A) receptors. Psychopharmacology (Berl), 2000. 149(3): p. 277–85.

20. Zang, Y., et al., Simultaneous Recordings of Neuronal Activities, Pup Calls, and Maternal Behaviors in Lactating Mice. eNeuro, 2026. 13(7).

21. Valtcheva, S., et al., Neural circuitry for maternal oxytocin release induced by infant cries. Nature, 2023. 621(7980): p. 788–795.

22. Mukherjee, D., C.T. Chen, and P.O. Kanold, Self-vocalizations activate the developing auditory cortex via an intracortical pathway. Sci Adv, 2026. 12(27): p. eaea2814.

23. Agarwalla, S., M.S. Yuvarani, and S. Bandyopadhyay, Alterations in the ultrasonic vocalization sequences in pups of an autism spectrum disorder mouse model: A longitudinal study over age and sex. Prog Neuropsychopharmacol Biol Psychiatry, 2025. 139: p. 111372.

24. Giua, G., et al., Sex-specific modulation of early life vocalization and cognition by Fmr1 gene dosage in a mouse model of Fragile X Syndrome. Biol Sex Differ, 2024. 15(1): p. 18.

25. Hermans, E.C., et al., Ultrasonic vocalization emission is altered following neonatal hypoxic-ischemic brain injury in mice. Behav Brain Res, 2024. 471: p. 115113.

26. De Filippis, B., L. Ricceri, and G. Laviola, Early postnatal behavioral changes in the Mecp2-308 truncation mouse model of Rett syndrome. Genes Brain Behav, 2010. 9(2): p. 213–23.

27. Potasiewicz, A., et al., Infant rat ultrasonic vocalizations in the neurodevelopmental model of schizophrenia. Sci Rep, 2025. 15(1): p. 27472.

28. Mukherjee, D., et al., Impaired Hearing and Altered Subplate Circuits During the First and Second Postnatal Weeks of Otoferlin-Deficient Mice. Cereb Cortex, 2022. 32(13): p. 2816–2830.

29. Roux, I., et al., Otoferlin, defective in a human deafness form, is essential for exocytosis at the auditory ribbon synapse. Cell, 2006. 127(2): p. 277–89.

30. Fonseca, A.H., et al., Analysis of ultrasonic vocalizations from mice using computer vision and machine learning. Elife, 2021. 10.

31. Premoli, M., et al., Mouse and rat ultrasonic vocalizations in neuroscience and neuropharmacology: State of the art and future applications. Eur J Neurosci, 2023. 57(12): p. 2062–2096.

32. Elrod, J., et al., Mouse pup ultrasonic vocalization repertoires shift with age and behavioral context across the first postnatal week. bioRxiv, 2026.

33. Hammerschmidt, K., et al., Mice do not require auditory input for the normal development of their ultrasonic vocalizations. BMC Neurosci, 2012. 13: p. 40.

34. Hakansson, J., et al., Aerodynamics and motor control of ultrasonic vocalizations for social communication in mice and rats. BMC Biol, 2022. 20(1): p. 3.

35. Kato, R., et al., Maternal approach behaviors toward neonatal calls are impaired by mother’s experiences of raising pups with a risk gene variant for autism. Dev Psychobiol, 2021. 63(1): p. 108–113.

36. Premoli, M., et al., Specific profile of ultrasonic communication in a mouse model of neurodevelopmental disorders. Sci Rep, 2019. 9(1): p. 15912.

37. Vieira, M. and R. Brown, Ultrasonic vocalizations and ontogenetic development in California mice (Peromyscus californicus). Behav Processes, 2002. 59(3): p. 147.

38. Branchi, I., D. Santucci, and E. Alleva, Ultrasonic vocalisation emitted by infant rodents: a tool for assessment of neurobehavioural development. Behav Brain Res, 2001. 125(1-2): p. 49–56.

39. Premoli, M., M. Memo, and S.A. Bonini, Ultrasonic vocalizations in mice: relevance for ethologic and neurodevelopmental disorders studies. Neural Regen Res, 2021. 16(6): p. 1158–1167.

