## Supplemental Figures for "Developmental Trajectory of Mouse Ultrasonic Vocalizations with and without Sensory Experience"

**Figure S1.**

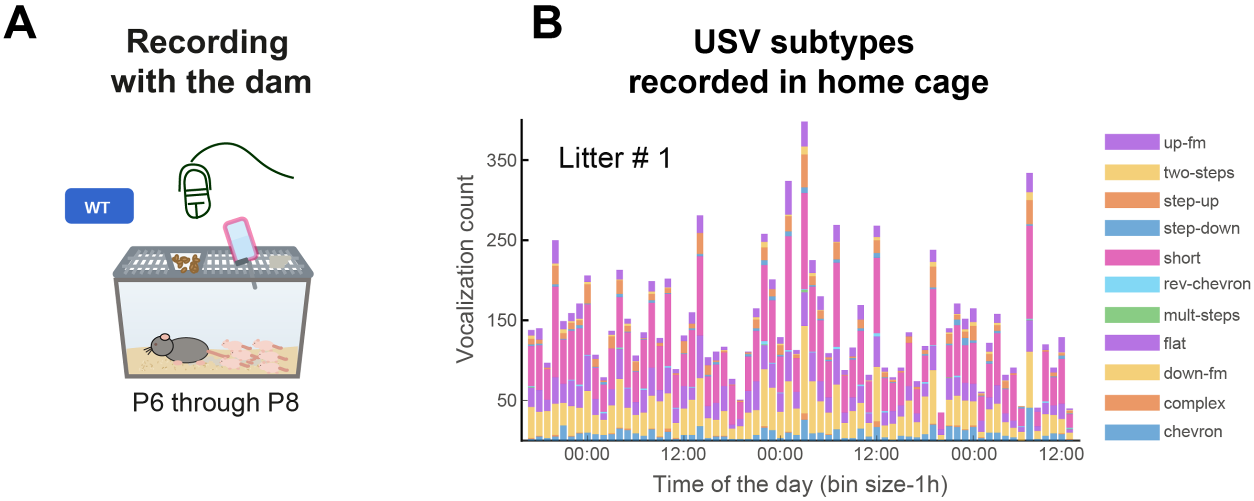



**Figure S1. Vocalizations are recorded in pups with the dam in home cages**

A. Cartoon showing recording of pups with the dam inside their home cages, using an ultrasonic microphone. B. All subtypes of vocalizations are identified in this setup.

### Figure S2.

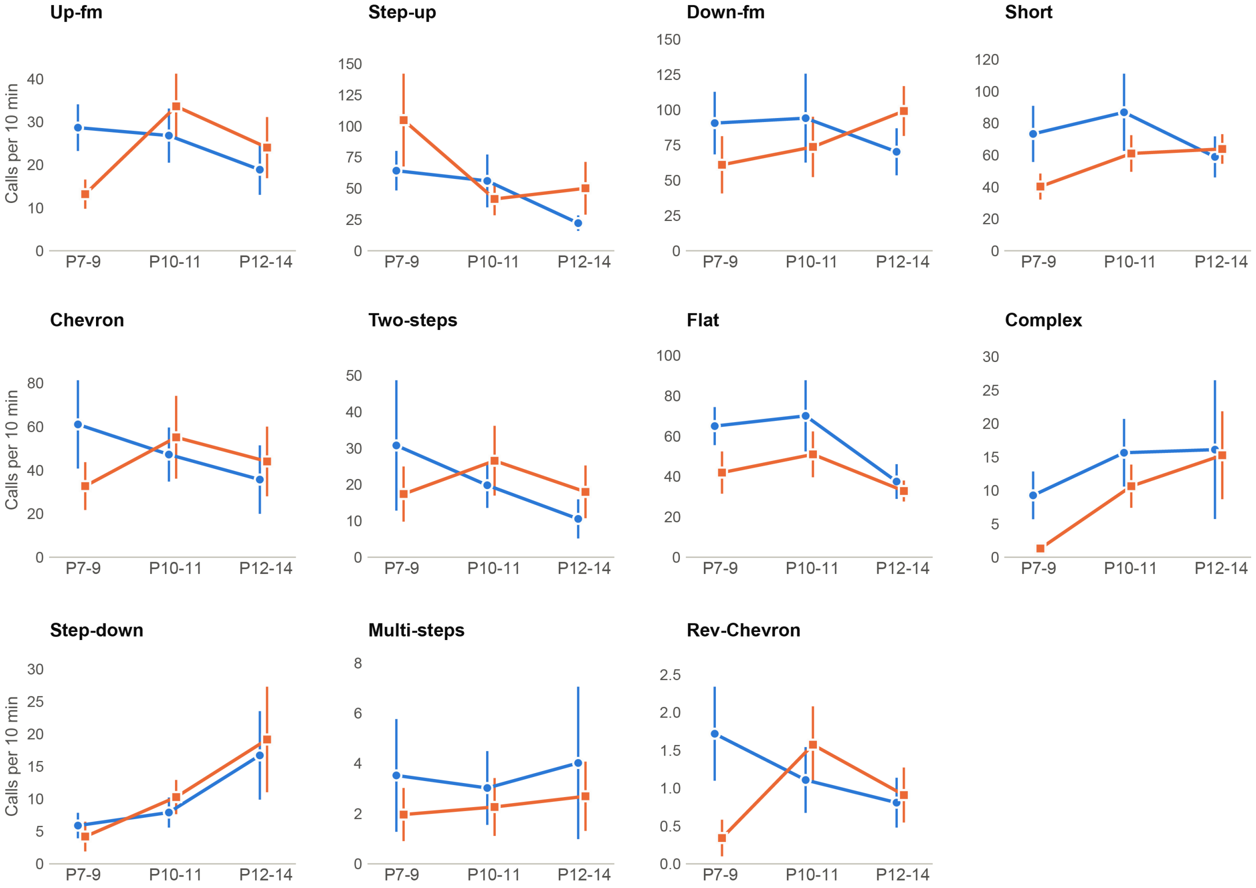


**Figure S2. Call rates do not differ between WT and *Otof*$^{-/-}$ pups.**

Line graphs showing call rates of USVs do not differ between WT and *Otof*$^{-/-}$ pups at any age.

### Figure S3.

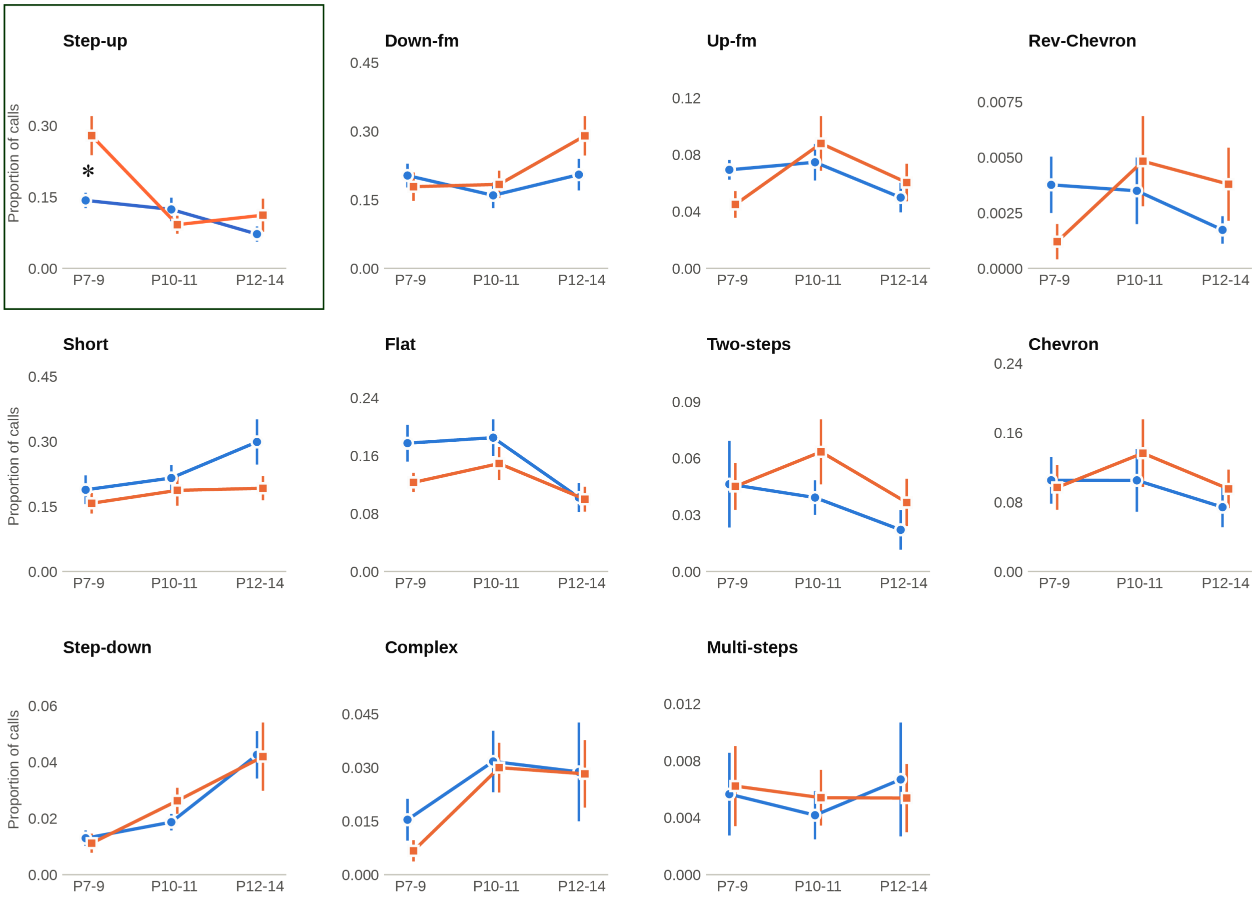


**Figure S3. Class proportions do not differ between WT and *Otof*$^{-/-}$ pups.**

Line graphs showing class proportions of USVs do not differ between WT and *Otof*$^{-/-}$ except for Step-up calls at P8-9.

### Figure S4.

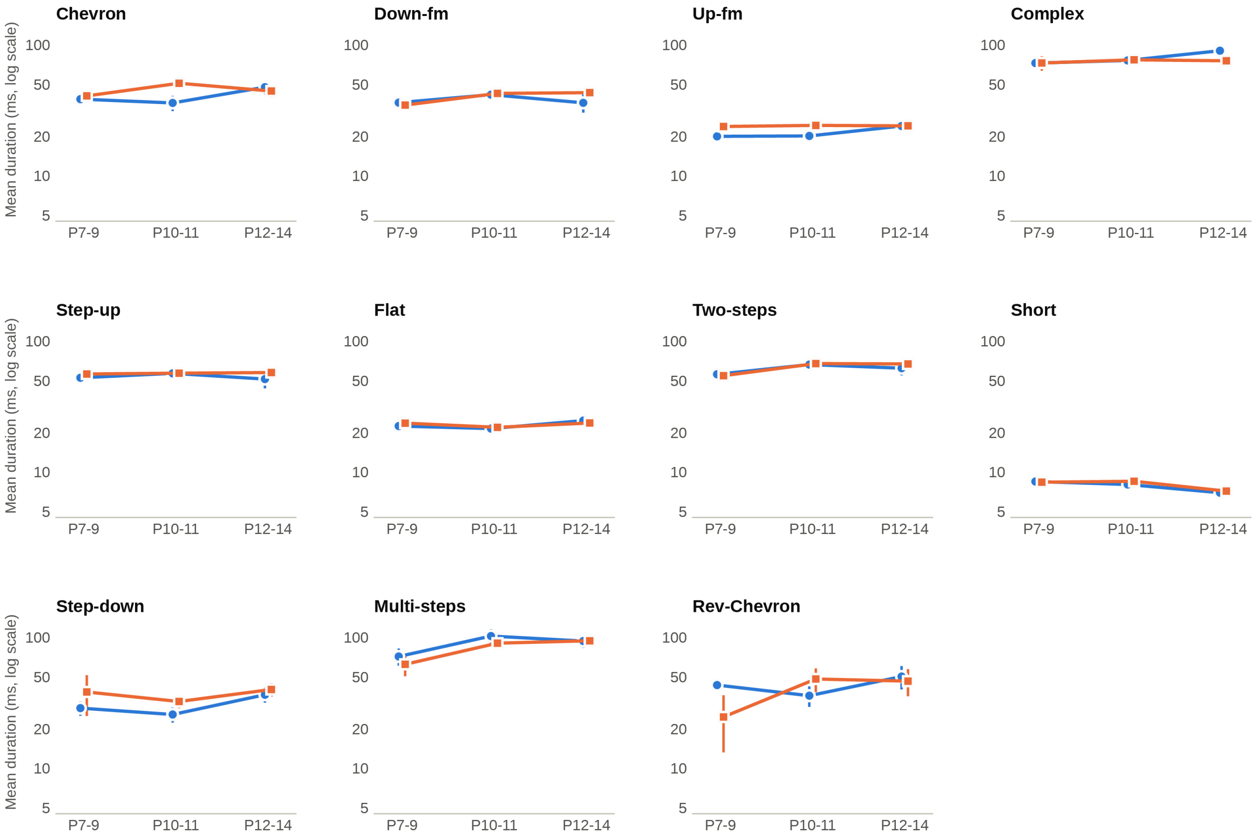



**Figure S4. Call durations do not differ between WT and $Otof^{-/-}$ pups.**

Line graphs showing call durations do not differ between WT and $Otof^{-/-}$ pups at any age.

### Figure S5.

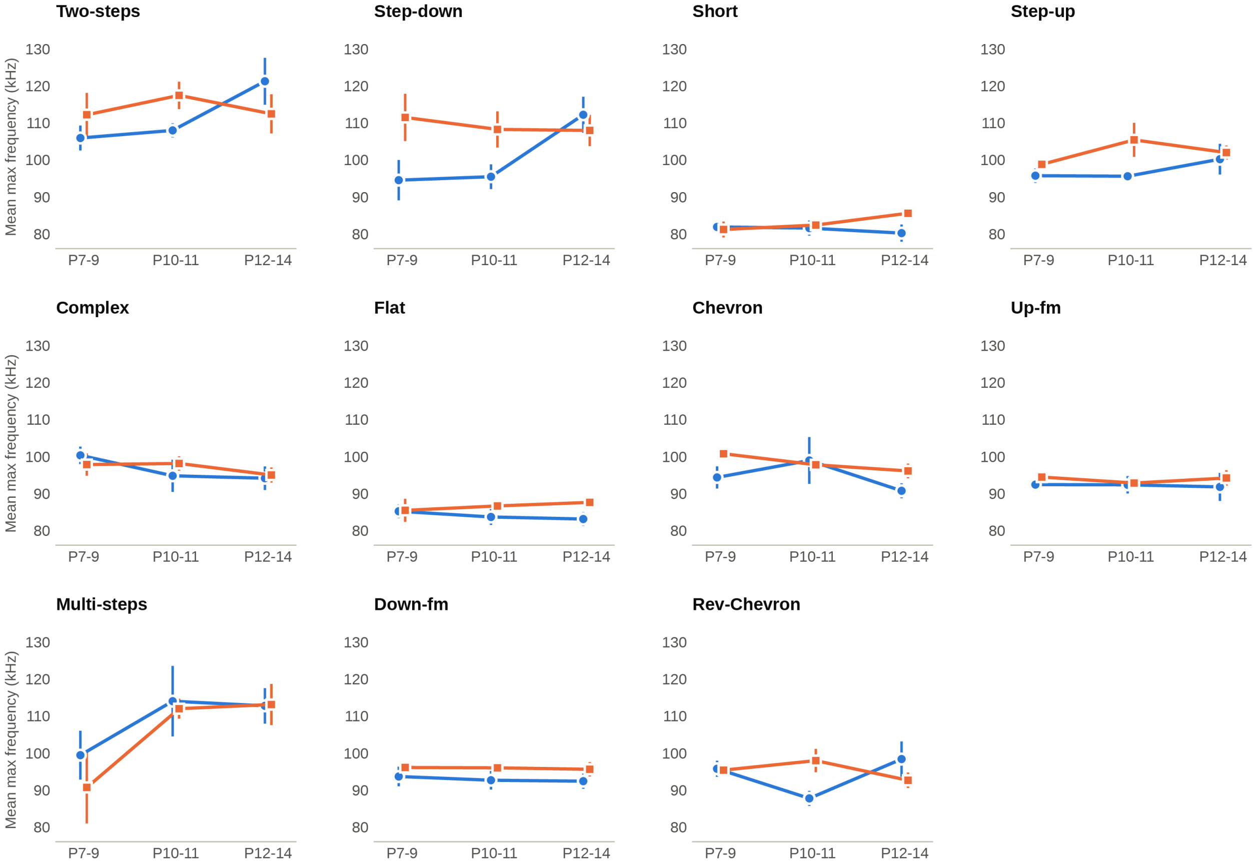


**Figure S5. Max. frequencies do not differ between WT and *Otof*$^{-/-}$ pups.**

Line graphs showing max. frequencies of most calls do not differ between WT and *Otof*$^{-/-}$ pups at any age.

### Figure S6.

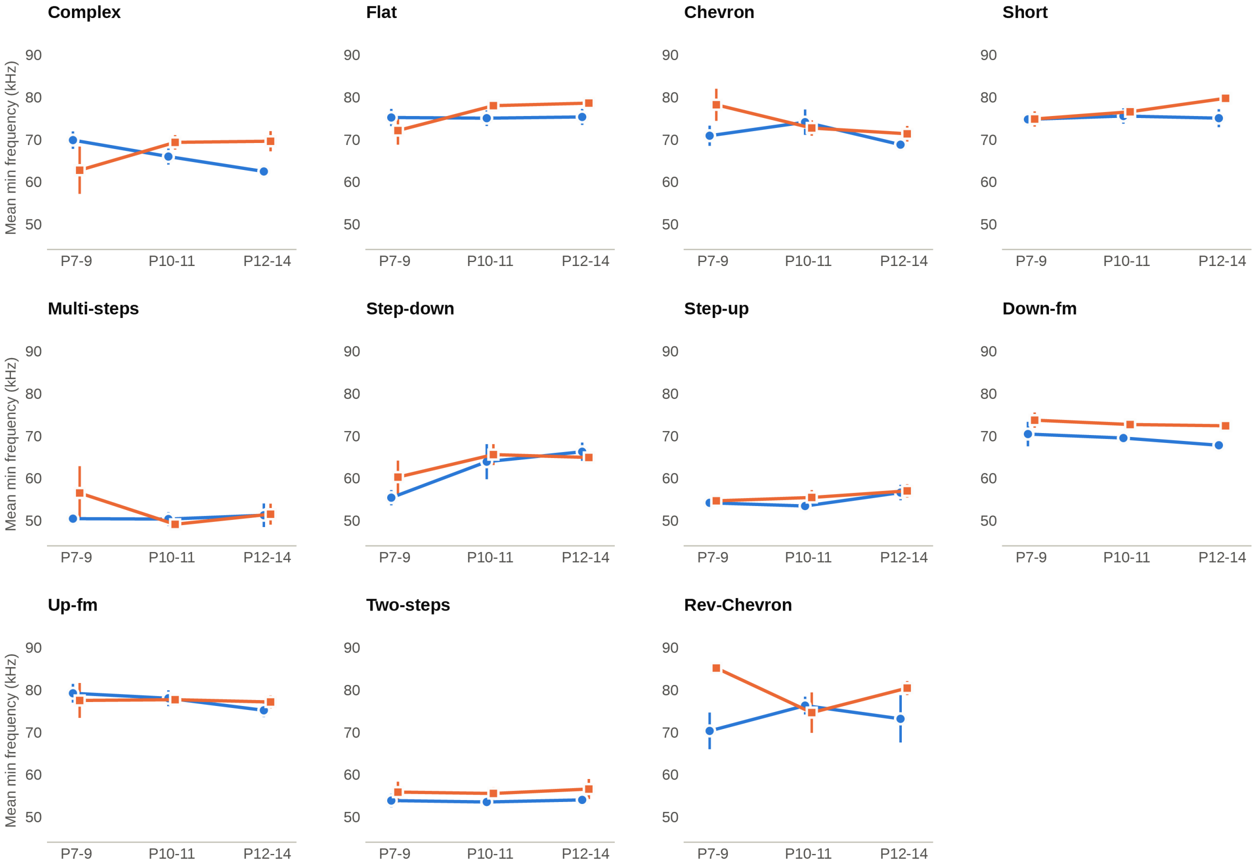


**Figure S6. Min. frequencies do not differ between WT and $Otof^{-/-}$ pups.**

Line graphs showing min. frequencies of most calls do not differ between WT and $Otof^{-/-}$ pups at any age.
